# ViroCatch: sensitive enrichment of divergent human-infecting viruses via nanopore adaptive sampling

**DOI:** 10.64898/2026.12.10.772541

**Authors:** Ryan Jaya, Taha Jalali, Ahmad Nazri Mohamed Naim, Kar Mun Lim, Zhenhao Gu, Chayaporn Suphavilai, Karrie Kwan Ki Ko, Muhammad Hafiz Ismail, Judith Chui Ching Wong, Rafael Peres da Silva, Niranjan Nagarajan

**Affiliations:** Yong Loo Lin School of Medicine, National University of Singapore, Singapore; Genome Institute of Singapore, Agency for Science, Technology and Research (A*STAR), Singapore; Environmental Health Institute, National Environment Agency, Singapore; School of Computing, National University of Singapore, Singapore; Department of Microbiology, Singapore General Hospital, Singapore

**Keywords:** nanopore sequencing, adaptive sampling, metagenomic surveillance, viral enrichment, convolutional neural network, wastewater surveillance

## Abstract

**Summary:** Nanopore adaptive sampling can enrich target sequences during sequencing, but mapping-based approaches lose sensitivity for reads that diverge from indexed genomes and cannot detect viruses absent from the reference. ViroCatch combines minimap2 with a compact DNA convolutional neural network trained with outlier exposure to recover viral read chunks missed by mapping. On held-out human-infecting viruses, ViroCatch achieved higher normalized ANI-recall AUC than minimap2 and ReadBouncer across 200, 400, and 800 bp chunks, while rejecting more than 98% of unseen background organisms. In adaptive-sampling simulations using real nanopore wastewater data with 0.01% viral spike-in, ViroCatch achieved the highest median absolute enrichment factor (AEF) AUC and significantly outperformed both baselines in paired genome-level comparisons. In MinKNOW playback of wastewater experimentally spiked with Enterovirus and Rhinovirus, ViroCatch achieved higher AEF than minimap2 and ReadBouncer at 0.01% spike-in, by 37.9% and 54.3% for Enterovirus and by 25.7% and 49.4% for Rhinovirus, respectively. ViroCatch thus extends nanopore adaptive sampling to viruses absent from the reference index, adding selective enrichment as a software-only layer at no additional wet-lab cost.

**Availability and Implementation:** ViroCatch is freely available under an open-source license at https://github.com/csb5/ViroCatch; the version reported here, together with documentation and the nanopore playback dataset of viruses spiked into wastewater, is archived at https://doi.org/10.5281/zenodo.25012239.

**Supplementary information:** Supplementary data, including dataset curation, model and training details, baseline tuning, and extended results, are available at *Bioinformatics* online.

## Introduction

Metagenomic sequencing is increasingly becoming central to viral surveillance because it can in principle detect any virus, including novel ones, directly from a sample without culture or prior knowledge of the target (Ren et al., 2020; Ko et al., 2022). Applied to environmental matrices such as wastewater, it enables population-scale, pathogen-agnostic monitoring that can provide early warning ahead of clinical reporting (Munteanu et al., 2026). The principal obstacle is abundance: human-infecting viruses are a vanishingly small fraction of the nucleic acid pool in environmental samples, swamped by bacterial, eukaryotic, bacteriophage, and free environmental DNA, so untargeted sequencing must reach prohibitive depth before a target virus is reliably observed (Corpuz et al., 2020).

Wet-lab strategies raise this ratio before sequencing. Hybridization-capture panels such as VirCapSeq-VERT achieve a 100- to 10,000-fold increase in on-target reads, but add reagent cost and hands-on time and enrich reliably only above roughly 80% identity to the probe set (Briese et al., 2015). Nanopore adaptive sampling (AS) offers a complementary, purely *in-silico* alternative: the sequencer inspects an early chunk of each read and, by reversing the pore voltage, ejects non-target molecules so capacity is redirected toward sequences of interest (Loose et al., 2016; Payne et al., 2021). AS enriches rare species from metagenomic communities (Martin et al., 2022), but most deployments are mapping-based: tools such as Readfish and ReadBouncer align early chunks to indexed genomes (Payne et al., 2021; Li, 2018; Ulrich et al., 2022), and related signal-alignment and learned approaches share a dependence on the target being represented in the reference (Kovaka et al., 2021; Weilguny et al., 2023; Yang et al., 2025). This assumption fails precisely for viruses, which are frequently only distantly related to anything in a database, and short divergent chunks are where alignment is least reliable. Alignment-free deep classifiers can instead recognize divergent and unknown viral sequences from short chunks (Ren et al., 2020), and neural long-read classifiers retain sensitivity where the reference database is incomplete, including on reads conventional methods leave unclassified (Peres da Silva et al., 2024), suggesting a route past this limit.

We present ViroCatch, a hybrid AS classifier for enriching human-infecting viruses. Early chunks that map to known viral references are accepted via minimap2 (Li, 2018); chunks that are unmapped or below the validation-selected mapping threshold are routed to a compact CNN. Because the CNN is trained with outlier exposure, it learns to reject unseen, novel background organisms, so users need not assemble a separate depletion index of non-targets; and with auxiliary taxonomy objectives it generalizes to viruses absent from the reference. We evaluate ViroCatch on ANI-stratified held-out human-infecting viruses, unseen non-target backgrounds, and simulated adaptive sampling over public nanopore wastewater sequencing data with viral spike-ins. To demonstrate its practical utility, we further evaluate ViroCatch on experimentally generated wastewater samples spiked with Enterovirus and Rhinovirus, and we release these runs as a nanopore playback dataset so that adaptive-sampling methods can be benchmarked on identical reads. Because every decision is made from the early chunk alone, ViroCatch relaxes the known-target assumption that constrains existing mapping-based approaches, and as a purely software layer it adds enrichment at no additional wet-lab cost.

## Materials and methods

### ViroCatch hybrid workflow

For each basecalled chunk, ViroCatch first applies a validation-tuned minimap2 reference-mapping classifier (Li, 2018); chunks called viral are accepted immediately. Chunks that are unmapped or below the selected decision threshold are routed to an alignment-free DNA CNN, and the final decision is viral if either stage accepts (Fig. 1A). This rule was fixed before held-out test evaluation. The design retains the precision and speed of mapping for known viruses while using a learned classifier to rescue divergent chunks; in deployment, ViroCatch-positive reads are kept in the pore and ViroCatch-negative reads are ejected by unblock.

**Figure 1.**
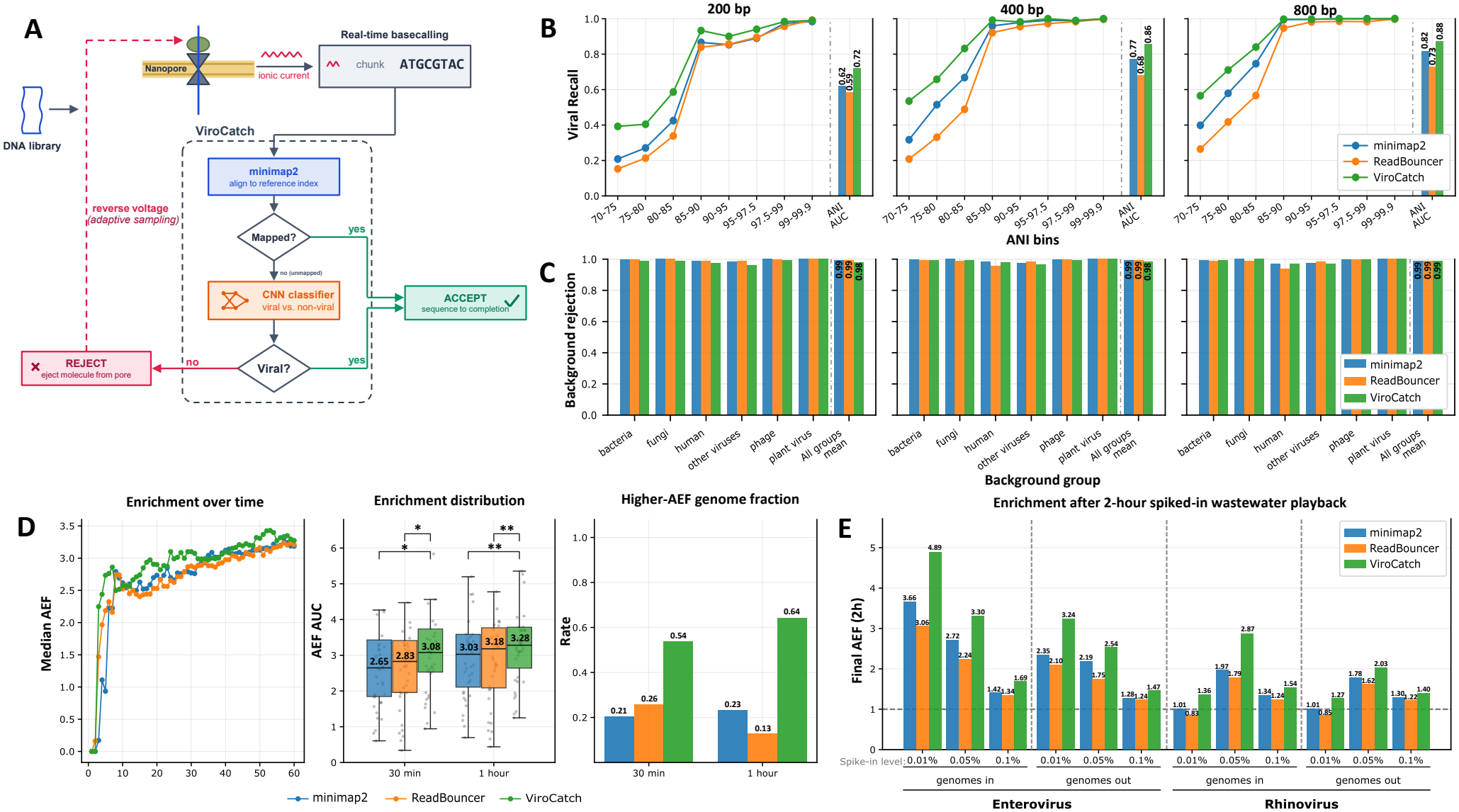
ViroCatch workflow and benchmark performance. (A) Hybrid decision rule: minimap2 accepts known viral chunks; minimap2-negative or unclassified chunks are evaluated by the CNN fallback. (B) Viral recall by ANI bin at 200, 400, and 800 bp, summarized by normalized ANI-recall AUC. (C) Background rejection on held-out negative organism groups for the same chunks. (D) Adaptive-sampling simulations on real nanopore wastewater reads at 0.01% viral spike-in: enrichment trajectories (left), genome-level AEF AUC distributions (center), and the fraction of spiked genomes for which each method achieves the higher AEF AUC (right). (E) MinKNOW playback of experimentally sequenced wastewater spiked with Enterovirus or Rhinovirus at 0.01%, 0.05%, and 0.1% relative abundance; final AEF after 2 h for each method, with the spike-in genome either included in or withheld from both the reference index and CNN training set. Extended results across all five chunk lengths, operating points, and spike-in levels are in the Supplementary.

### Benchmark design

Positive genomes were drawn from a RefSeq Viral snapshot (O’Leary et al., 2016), restricted to human-infecting viruses using Virus-Host DB host annotations (Mihara et al., 2016). To evaluate performance as a function of novelty, held-out validation and test viruses were stratified by average nucleotide identity (ANI) to the nearest genome retained in the training-only viral index, computed with a CheckV-style calculation (Nayfach et al., 2021) across ANI bins from 70% to 99.9%. Negative controls spanned bacteria, human, fungi, plant organelles, phage, plant viruses, and other viruses, with held-out genomes reserved for testing. Because live adaptive sampling relies on fast, lower-accuracy basecalling, reads were simulated with Badread (Wick, 2019) at a mean read identity of approximately 91% and split into fixed sequential chunks of 200, 400, 600, 800, and 1000 bp; identical chunk truth sets were used for all methods. Full curation, split, and simulation details are in Supplementary S1.

### Baselines

We compared ViroCatch with minimap2 (Li, 2018) and ReadBouncer (Ulrich et al., 2022) as mapping-based baselines; CNN-only results are reported in the Supplementary. Both baselines used the same training-only viral reference set, with minimap2 parameters selected on validation data under a strict *≥*99% background-rejection constraint and then frozen (Supplementary S3). The CNN embeds nucleotides and applies a residual convolutional trunk, with training-time augmentation approximating FAST-mode basecalling noise. Its multi-task loss combines viral/non-viral classification, outlier exposure for unseen organisms (Hendrycks et al., 2019), and auxiliary genus/family/species classification; checkpoints were selected at the same 99% background-rejection operating point (Supplementary S2).

### Wastewater spike-in simulation

Adaptive-sampling enrichment was evaluated with SimReadUntil, an ONT ReadUntil-compatible simulator used here as a live-sequencing proxy (Mordig et al., 2024). The background read pool was a public municipal-wastewater nanopore metagenomic dataset from Hong Kong (Che et al., 2019), so that community composition and error profile remain close to a real deployment. FAST-like reads from held-out test viruses were spiked into this pool, and each one-hour run split 512 pores into 256 control pores (sequencing normally) and 256 adaptive pores that received one chunk before a keep/eject decision. Following the adaptive-versus-control design of Yang *et al*., we report the absolute enrichment factor (AEF), the increase in target coverage in the adaptive group relative to the matched control group, which unlike headline fold-enrichment numbers also reflects channel-activity maintenance and rejection speed (Yang et al., 2025). AEF is summarized as a time-normalized AUC and compared across methods with genome-level paired sign tests. The grid spanned 39 held-out spike-in genomes, three spike-in levels (0.01%, 0.05%, 0.1%), two randomized read pools per condition, and three methods (702 runs); details are in Supplementary S4.

### Wet-lab spike-in and MinKNOW playback experiment

Wastewater samples were converted to cDNA, as were Twist Bioscience synthetic Human enterovirus 68 and Human rhinovirus 89 RNA controls. Viral cDNA was spiked into the wastewater-derived cDNA at nominal relative abundances of 0.01%, 0.05%, and 0.1% before nanopore library preparation, and libraries were sequenced for two hours. The resulting runs were replayed through each adaptive-sampling method using MinKNOW playback, with the spike-in genome either included in or withheld from the viral reference index and CNN training set, and enrichment quantified as the final AEF after two hours (Supplementary S4).

## Results

### ViroCatch improves sensitivity for divergent human-infecting viruses

We evaluated ViroCatch, minimap2, and ReadBouncer on the same fixed FAST-simulated test reads, stratifying recall by chunk length and by ANI to the nearest viral genome in the training-only index (Fig. 1B). This is a deliberately challenging setting: the exact test genome is excluded from the reference index and, in the lowest ANI bins, only distant relatives remain. Across the selected chunk lengths, ViroCatch achieved the highest normalized ANI-recall AUC: 72.0% at 200 bp versus 62.2% for minimap2 and 58.6% for ReadBouncer; 85.7% at 400 bp versus 77.2% and 68.2%, respectively; and 87.5% at 800 bp versus 81.7% and 72.8%. Longer chunks improved performance, but ViroCatch retained its advantage over both mapping-based baselines. The largest gains over minimap2 occurred in the most divergent 70–75% ANI bin, where ViroCatch achieved 39.2% versus 20.8% recall at 200 bp, 53.5% versus 31.7% at 400 bp, and 56.5% versus 39.9% at 800 bp. At high ANI, performance converged as reads became increasingly similar to indexed references, indicating that the CNN fallback rescues divergent viral reads missed by mapping while retaining the strength of minimap2 for near-reference sequences (Supplementary Fig. S2).

### ViroCatch specificity generalizes to unseen background organisms

Improved sensitivity is useful only if abundant non-target reads are still rejected. We evaluated background rejection on held-out non-target genomes using the same frozen thresholds and chunks (Fig. 1C). The negatives were intentionally heterogeneous: bacterial and human genomes are compositionally distinct from human-infecting viruses, whereas bacteriophages, plant viruses, and other viruses provide a stricter test. At 200/400/800 bp, minimap2 rejected 99.46%, 99.10%, and 99.00% and ReadBouncer 99.40%, 99.09%, and 98.91%, against 98.10%, 98.40%, and 98.84% for ViroCatch. This roughly one-percentage-point difference is the expected cost of giving minimap2-negative reads a second opportunity for acceptance; because the baselines were tuned to a *≥*99% rejection constraint while ViroCatch was not, the sensitivity comparison above is conservative with respect to ViroCatch.

Critically, the held-out negative genomes were used neither to train the CNN nor to select its thresholds, so ViroCatch had to generalize to unseen background sequence rather than memorize specific non-target genomes. The same pattern was observed across all five chunk lengths (Supplementary Fig. S3).

### ViroCatch delivers the strongest enrichment in wastewater spike-in simulations

Finally, we tested whether the offline gains translate into adaptive-sampling enrichment at realistic low prevalence. Using SimReadUntil as a live-sequencing proxy (Mordig et al., 2024), we spiked held-out test viruses into real nanopore wastewater reads and compared minimap2, ReadBouncer, and ViroCatch (Fig. 1D) at the 0.01% level, the lowest and therefore most stringent prevalence. AEF was computed against the matched control pores from the same run (Yang et al., 2025). Each of the 39 held-out spike-in genomes, the same divergent test genomes spanning the ANI bins of Fig. 1B, was simulated under all three methods, permitting paired genome-by-genome comparison.

ViroCatch produced the strongest enrichment trajectory (Fig. 1D, left), rising within the first few minutes and remaining at or above both baselines for the full hour. Summarizing each genome’s trajectory as a time-normalized AEF AUC and averaging the two replicate read pools (Fig. 1D, center), ViroCatch had the highest median AEF AUC at both windows: 3.08 at 30 min and 3.28 at 1 h, above minimap2 (2.65 and 3.03) and ReadBouncer (2.83 and 3.18). One-sided sign tests across the 39 spike genomes confirmed that ViroCatch exceeded each baseline at both windows (versus minimap2, *p* = 0.027 at 30 min and *p* = 0.0017 at 1 h; versus ReadBouncer, *p* = 0.027 and *p* = 0.0017), with positive median paired differences throughout (+0.35 and +0.37 versus minimap2, +0.30 and +0.45 versus ReadBouncer).

Counting, for every spike genome, which method reached the highest AEF AUC (Fig. 1D, right), ViroCatch won on the largest share at both windows: 54% at 30 min and 64% at 1 h, against 21% and 23% for minimap2 and 26% and 13% for ReadBouncer. The advantage is therefore broad rather than driven by a few large-effect genomes, and it held at the higher 0.05% and 0.1% spike-in levels (Supplementary Fig. S5).

### ViroCatch improves viral enrichment in wastewater MinKNOW playback

To test whether the simulated gains translate to experimentally generated nanopore data, we evaluated the spiked wastewater runs by MinKNOW playback (Fig. 1E). ViroCatch achieved a higher final AEF than both minimap2 (MinKNOW’s default adaptive-sampling classifier) and ReadBouncer across both viruses, all three spike-in levels, and both reference settings, and the advantage persisted when the exact spike-in genome was withheld, the more challenging unseen-target setting. At 0.01% abundance with the spike-in genomes withheld, ViroCatch improved AEF by 37.9% over minimap2 and 54.3% over ReadBouncer for Enterovirus, and by 25.7% and 49.4%, respectively, for Rhinovirus. The observed AEFs were consistent in magnitude with previous adaptive-sampling benchmarks (Yang et al., 2025), and the proportion of spike-in viral reads missed by minimap2 and rescued by the CNN fallback is shown in Supplementary Fig. S6, with full two-hour trajectories in Supplementary Fig. S7.

## Discussion and conclusion

ViroCatch shows that a hybrid rule (reference mapping first, learned fallback second) improves early viral recognition for nanopore adaptive sampling without discarding the specificity of mapping. The gains concentrate where they matter most: divergent viruses many percentage points of ANI from any reference, and the low-prevalence wastewater regime where enrichment speed determines yield. Two design choices drive the result. Auxiliary taxonomy objectives push the CNN to encode features that transfer to viruses absent from training, and outlier exposure trains it to stay uncertain on organisms it has never seen, so the model rejects novel background rather than overcommitting. Restricting the CNN to minimap2-negative chunks bounds both its specificity cost and its runtime (Supplementary Fig. S4). MinKNOW playback additionally allowed all methods to be scored on the same experimentally generated data, separating adaptive-sampling performance from run-to-run sequencing variability.

Several practical considerations follow. ViroCatch accepts slightly more background than mapping alone, but in an enrichment setting this trade-off is favorable: the additional reads are a small fraction of output and can be filtered after sequencing. The fallback model is compact, about 9.7 million parameters (roughly 39 MB), yet compresses a vast and open-ended space of non-target sequence into a single classifier; representing the same negative space by mapping would require a large and ever-growing depletion index. Repeated ejection might be expected to degrade pore lifetime, but the available evidence suggests this effect is modest (Martin et al., 2022; Xu et al., 2026). As a software layer, ViroCatch composes with existing workflows: it can be applied to untreated environmental samples or layered on top of samples already enriched by wet-lab capture, adding selective enrichment at no additional reagent cost, and is most useful when target references are incomplete. Two limitations bound these claims: whether the additional coverage improves downstream viral identification and characterization was not evaluated here, and whether the gains extend to air or other water matrices requires validation in those matrices. ViroCatch nonetheless offers a practical, software-only route to enriching divergent human-infecting viruses, and its hybrid template generalizes to other targets for which references are incomplete.

## Data availability

The ViroCatch source code, trained model weights, and documentation are freely available under an open-source license at https://github.com/csb5/ViroCatch. The version reported here is archived at Zenodo (https://doi.org/10.5281/zenodo.25012239) together with the nanopore sequencing data generated for this study, released as a MinKNOW playback dataset of Enterovirus and Rhinovirus spiked into wastewater at 0.01%, 0.05%, and 0.1%, so that adaptive-sampling methods can be compared on identical reads. Viral genomes were obtained from RefSeq Viral (O’Leary et al., 2016) and host annotations from Virus-Host DB (Mihara et al., 2016); the background wastewater read pool is the publicly available dataset of Che *et al*. (Che et al., 2019). Genome accession lists for all training, validation, and test splits are provided in Supplementary S1.

## Supplementary Note

This Supplementary Note collects the dataset, model, baseline, and extended-result details that support the main text. Section numbers (S1–S5) are referenced from the main Materials and methods and Results.

### S1 Dataset details and creation

#### Human-infecting virus curation

The positive genome pool was built from the RefSeq Viral snapshot dated 29 April 2026 (O’Leary et al., 2016). Human-infecting viruses were identified by joining RefSeq Viral metadata to Virus-Host DB host annotations (Mihara et al., 2016) and retaining accessions linked to *Homo sapiens* or human host terms. Rows with phage- or bacteriophage-like annotations were removed from the target positive pool, and plant-virus-like rows were filtered using word-aware taxonomic matching, so that human viral names containing plant-like substrings were not removed accidentally. Curation produced a frozen table of curated human viruses, an excluded-row audit, and the genome list used for ANI selection.

#### ANI-aware validation and test design

To evaluate performance as a function of novelty, held-out positive genomes were assigned by average nucleotide identity (ANI) to the nearest genome retained in the training-only viral index. Pairwise similarities were computed with the CheckV-style BLASTN ANI calculation (Nayfach et al., 2021), using complete viral genomes as reference-quality units. Candidate validation and test viruses were drawn from ANI bins of 70–75, 75–80, 80–85, 85–90, 90–95, 95–97.5, 97.5–99, and 99–99.9%, selecting up to five validation and five test genomes per bin. The training-only (“fair”) minimap2 index contained only training positive genomes and explicitly excluded validation and test positives. Split assignments were written to fixed manifests and reused for minimap2, CNN, and hybrid evaluation, so all methods were scored on identical held-out reads.

#### Negative controls and wastewater mixture

Background genomes reflected non-target classes expected in environmental metagenomes. The training negative pools contained 1000 bacterial, 400 phage, and 1200 other-virus genomes, two fungal genomes, one plant-organelle genome, and one plant-virus genome, with the human reference reused for training and validation. Validation negatives included 50 bacterial, 50 phage, and 100 other-virus genomes plus one each of fungi, plant organelle, and plant virus. Test negatives included 50 bacterial, 50 phage, and 100 other-virus genomes, one human genome, and one each of fungi, plant organelle, and plant virus. The wastewater-mixture benchmark contained 500,000 simulated reads in proportions 1% held-out target virus, 65% bacteria, 3% human, 2% fungi, 2% plant organelle, 10% phage, 3% plant virus, and 14% other viruses.

#### Nanopore read simulation and chunk generation

Synthetic reads were generated with Badread using the project FAST profile (Wick, 2019): the nanopore2023 error and q-score models, an identity distribution of 91,96,3 (mean read identity about 91%, i.e. roughly 9% error, approximating real FAST-mode basecalling), a mean read length of 6000 bp, and 30-fold coverage. Adapter, junk, random, chimeric, and glitch reads were disabled so benchmark error was driven by the nanopore model. Each read was converted to fixed sequential chunks of 200, 400, 600, 800, and 1000 bp from the read start, and identical chunk truth files were used for every method.

### S2 CNN model and training

#### Architecture

The ViroCatch fallback classifier was a DNA-only CNN (Fig. S1) with about 9.7 million parameters (roughly 39 MB in single precision). DNA chunks were tokenized with a five-symbol vocabulary (A/C/G/T and an unknown symbol) and embedded into 32 dimensions; the maximum input length was 1000 bp. The convolutional trunk used 896 channels, a 31 bp kernel, and eight residual convolutional blocks (Conv1d, normalization, ReLU, residual connection) with dropout 0.15, followed by global pooling and a 320-dimensional shared hidden layer. From the shared representation, a binary viral/non-viral head produced the adaptive-sampling decision, while auxiliary genus, family, and species heads and an outlier-exposure head shaped the representation during training only.

#### Online sampling and augmentation

Training used online sampling from training genomes rather than a fixed offline read table. Each epoch sampled 100,000 chunks with equal weight on 200, 400, 600, 800, and 1000 bp. Online batches were 70% viral and 30% background, and the background component was sampled as 35% bacteria, 25% phage, 20% other viruses, 10% human, 5% fungi, and 5% plant virus. Training-time data augmentation matched the FAST validation/test profile (uniform identity 0.91–0.96; error mass 57% substitutions, 21.5% insertions, 21.5% deletions), and random reverse-complementation was enabled, exposing the model to both strands and realistic nanopore error while keeping validation/test reads fixed.

#### Loss and optimization

The loss combined binary classification (weight 1.0) with auxiliary genus, family, and species terms (weights 0.25, 0.15, 0.05) and an outlier-exposure entropy term (weight 0.02) that drives uncertain predictions on organisms absent from training (Hendrycks et al., 2019); label smoothing was 0.01 and taxonomy losses were warmed up over five epochs. Models were trained for up to 2000 epochs (minimum 500) with AdamW (Loshchilov and Hutter, 2019) (weight decay 10^*−*4^, learning rate 7 *×* 10^*−*4^, warmup-cosine schedule with 25 warmup epochs, minimum learning-rate fraction 0.05, gradient clipping 1.0), using bf16-mixed precision and distributed data parallelism on four GPUs at batch size 512 in PyTorch (Paszke et al., 2019). Checkpoints were selected on a validation-only objective that maximizes viral recall while enforcing a strict 99% background-rejection operating point. This learned component follows the broader observation that deep viral classifiers recover signal missed by direct reference matching (Ren et al., 2020; Peng et al., 2024).

**Figure S1:**
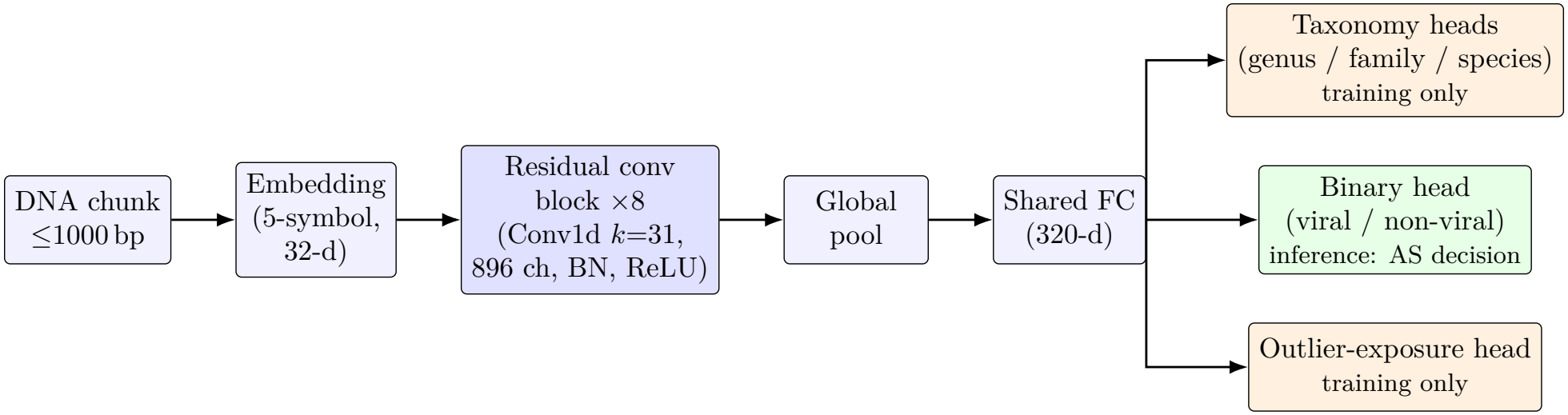
ViroCatch CNN fallback architecture. A DNA chunk (*≤*1000 bp) is tokenized and embedded, passed through eight residual 1D convolutional blocks (896 channels, 31 bp kernel, each computing **x** + Conv(**x**)) and global pooling, then a shared 320-dimensional layer. The binary viral/non-viral head produces the adaptive-sampling decision at inference; auxiliary taxonomy heads and an outlier-exposure head are used during training only, encouraging generalization to divergent/unseen viruses and calibrated rejection of unseen background organisms.

### S3 Minimap2 and ReadBouncer baseline and validation-only tuning

The fair mapping baseline was minimap2 with the training-only viral index (Li, 2018). During validation, minimap2 scanned the short-read (sr) preset over minimizer lengths *k* ∈ *{*11, 13, 15*}*, minimizer windows *w* ∈ *{*5, 10, 20*}*, and mapping-quality thresholds of 0, 10, 20, 30, 40, and 60. The selected setting was the highest validation score satisfying at least 99% background rejection on validation negatives (*k* = 13, *w* = 5, mapq threshold 0). This choice was frozen before evaluation on viral test, negative test, and wastewater-mixture reads. Upper-bound indexes containing held-out or all human viruses were not used in the main comparisons. For PAF output, unmapped reads were retained with score 0, and divergence tags (dv:f/de:f) were preferred when computing identity.

ReadBouncer was included as an additional baseline using the same training-only viral reference (Ulrich et al., 2022). ReadBouncer parameters were optimized using a two-stage validation-only grid search. The initial coarse grid search evaluated *k*-mer lengths ∈ *{*11, 13, 15*}*, fragment sizes ∈ *{*10,000, 25,000, 50,000, 100,000*}* bp, expected sequencing-error rates ∈ *{*0.02, 0.05, 0.10, 0.15*}*, a fixed chunk length of 200 bp, and maximum numbers of chunks ∈ *{*1, 2, 3, 4, 5*}*. A subsequent narrower refinement search evaluated *k*-mer lengths ∈ *{*9, 10, 11, 12*}*, fragment sizes ∈ *{*5,000, 7,500, 10,000, 15,000*}* bp, expected sequencing-error rates ∈ *{*0.06, 0.08, 0.10, 0.12*}*, a fixed chunk length of 200 bp, and maximum numbers of chunks ∈ *{*1, 2, 3*}*. Similar to minimap2, the configuration with the highest viral recall among those achieving at least 99% background rejection on the validation negatives was selected (*k*-mer length = 12, fragment size = 7,500 bp, expected sequencing-error rate = 0.10, chunk length = 200 bp, and maximum number of chunks = 3). These parameters were frozen before evaluation on the viral test, negative test, and wastewater-mixture reads.

### S4 Hybrid inference and SimReadUntil simulation

#### Hybrid rule and rescue accounting

For each chunk, minimap2, CNN, and hybrid predictions were matched by dataset, read identifier, and chunk length. The hybrid rule is deterministic: minimap2-positive chunks remain positive, and minimap2-negative chunks take the CNN decision. On viral test reads, the CNN rescued additional true positives beyond minimap2 (e.g. at 200 bp minimap2 called 1743/2463 viral chunks positive and the CNN rescued 190 more; at 400 bp 1993/2433 with 160 rescued; at 800 bp 2019/2365 with 106 rescued). On negative test reads the same fallback added a small number of false positives that decreased with chunk length (e.g. 406 additional acceptances at 200 bp, 208 at 400 bp, and 46 at 800 bp). Runtime for ViroCatch counts the minimap2 pass over all reads plus a CNN pass only over minimap2-negative reads.

#### SimReadUntil setup

Enrichment was evaluated with SimReadUntil, an ONT ReadUntil-compatible simulator used as a live-sequencing proxy rather than wet-lab MinKNOW validation (Mordig et al., 2024). The input pool was a public Hong Kong municipal-wastewater nanopore metagenome (Che et al., 2019) into which FAST-like viral spike-in reads were inserted from held-out test genomes across the ANI bins. Each one-hour run used 512 channels split deterministically into 256 control pores and 256 adaptive pores. Control pores sequenced normally; adaptive pores received one 400 bp chunk before a decision, with a viral decision triggering stop_receiving (the read continues without further overhead) and a non-viral decision triggering unblock. Following Yang *et al*. (Yang et al., 2025), the absolute enrichment factor (AEF) was the spike-in fraction in adaptive pores divided by that in the matched control pores; we also computed time-normalized AEF AUC over 30 min and 1 h and used genome-level paired sign tests after averaging the two replicate read pools per spike genome. The completed grid contained 39 held-out spike genomes, three spike-in levels (0.01%, 0.05%, 0.1%), two independent replicate read pools per condition, and four methods (minimap2, ReadBouncer, CNN, and ViroCatch), for 936 one-hour runs.

### S5 Extended results and figures

#### Recall across all chunk lengths

The ANI-recall ranking in the main text holds across all five chunk lengths (Fig. S2). Overall viral recall in the wastewater-mixture evaluation increases monotonically with chunk length for every method, and ViroCatch is highest at all lengths (Table S1).

**Figure S2:**
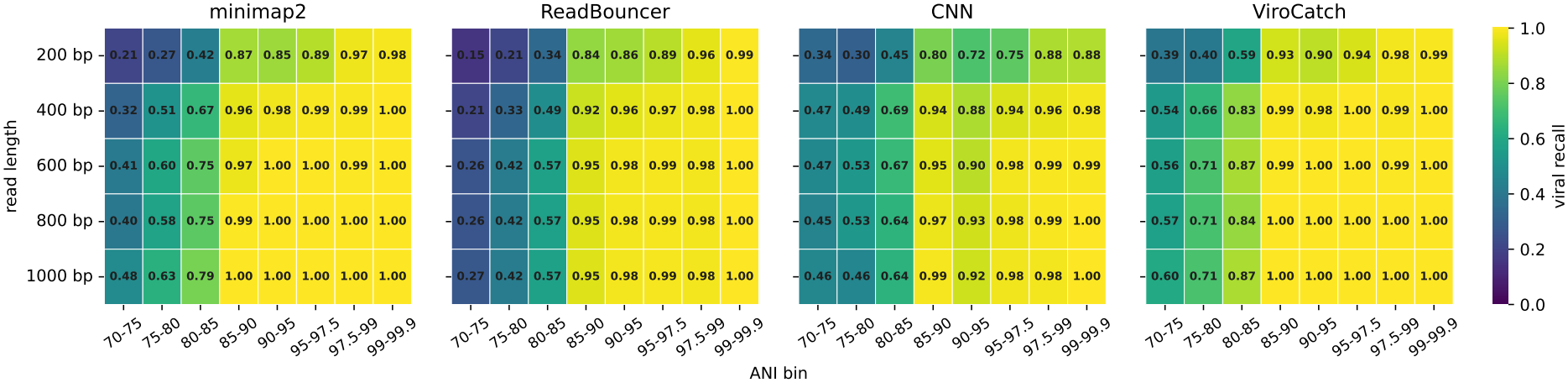
Viral recall by ANI bin for minimap2, ReadBouncer, CNN, and ViroCatch across all five chunk lengths (200, 400, 600, 800, 1000 bp). This is the all-chunk-length version of main Fig. 1B.

**Table S1:** Overall viral recall (%) by chunk length in the wastewater-mixture evaluation (training-only index).

| Method | 200 | 400 | 600 | 800 | 1000 |
|---|---|---|---|---|---|
| minimap2 | 70.3 | 81.5 | 85.9 | 87.4 | 90.2 |
| ReadBouncer | 67.5 | 75.5 | 79.9 | 81.4 | 81.7 |
| CNN | 64.9 | 79.8 | 81.2 | 83.2 | 84.1 |
| ViroCatch | 77.5 | 87.6 | 89.3 | 90.6 | 92.6 |

#### Background rejection across all chunk lengths

Background rejection by negative organism group, summarized across all five chunk lengths, is shown in Fig. S3 (the all-chunk-length version of main Fig. 1C).

**Figure S3:**
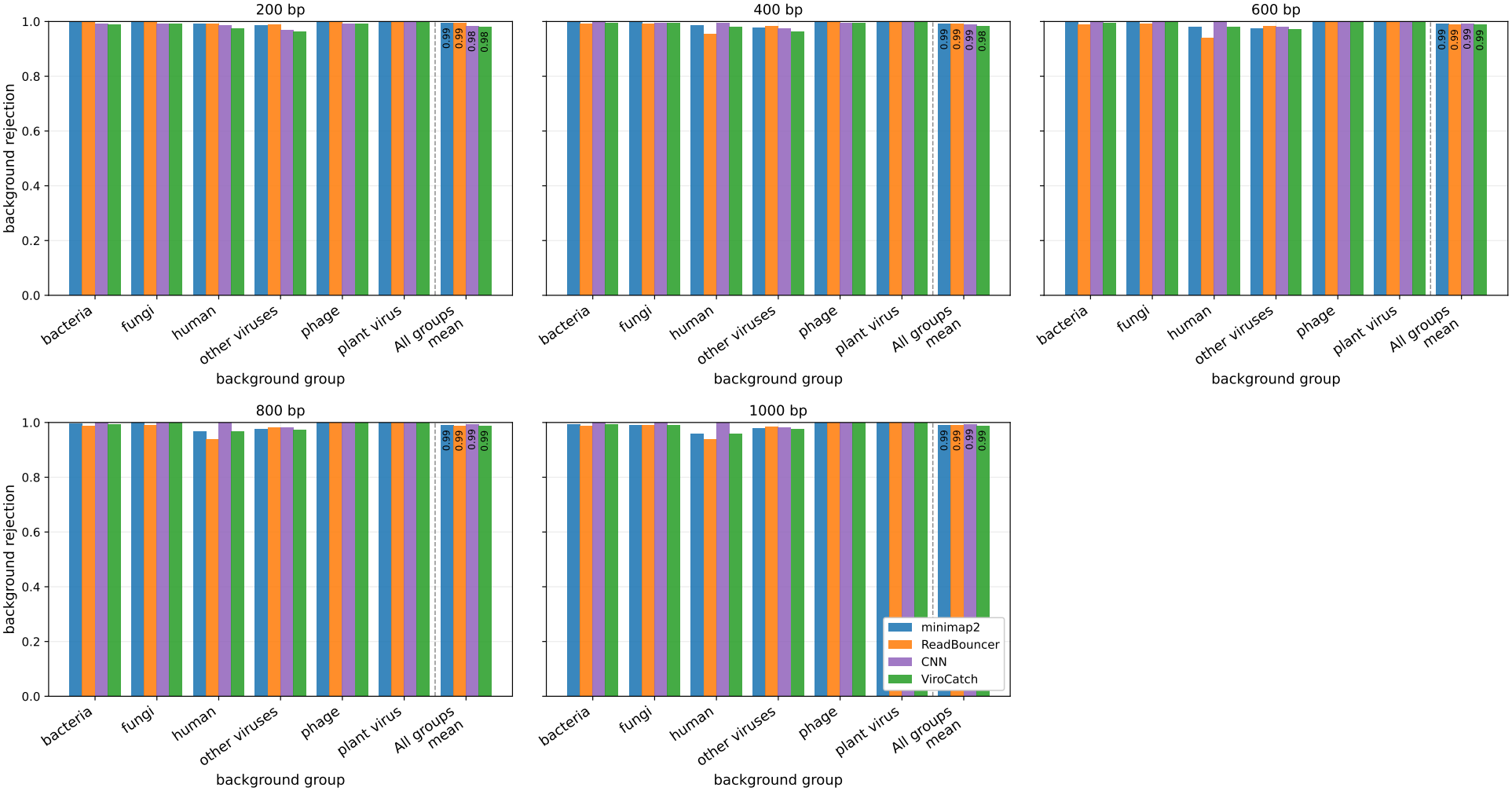
Background rejection on held-out negative organism groups for minimap2, ReadBouncer, CNN, and ViroCatch across all five chunk lengths, with the weighted all-group mean. All-chunk-length version of main Fig. 1C.

#### Operating-point sensitivity

The main results use a 99% validation background-rejection operating point. The ANI-recall ranking is preserved at the more permissive 90% and 95% validation operating points (Fig. S4).

**Figure S4:**
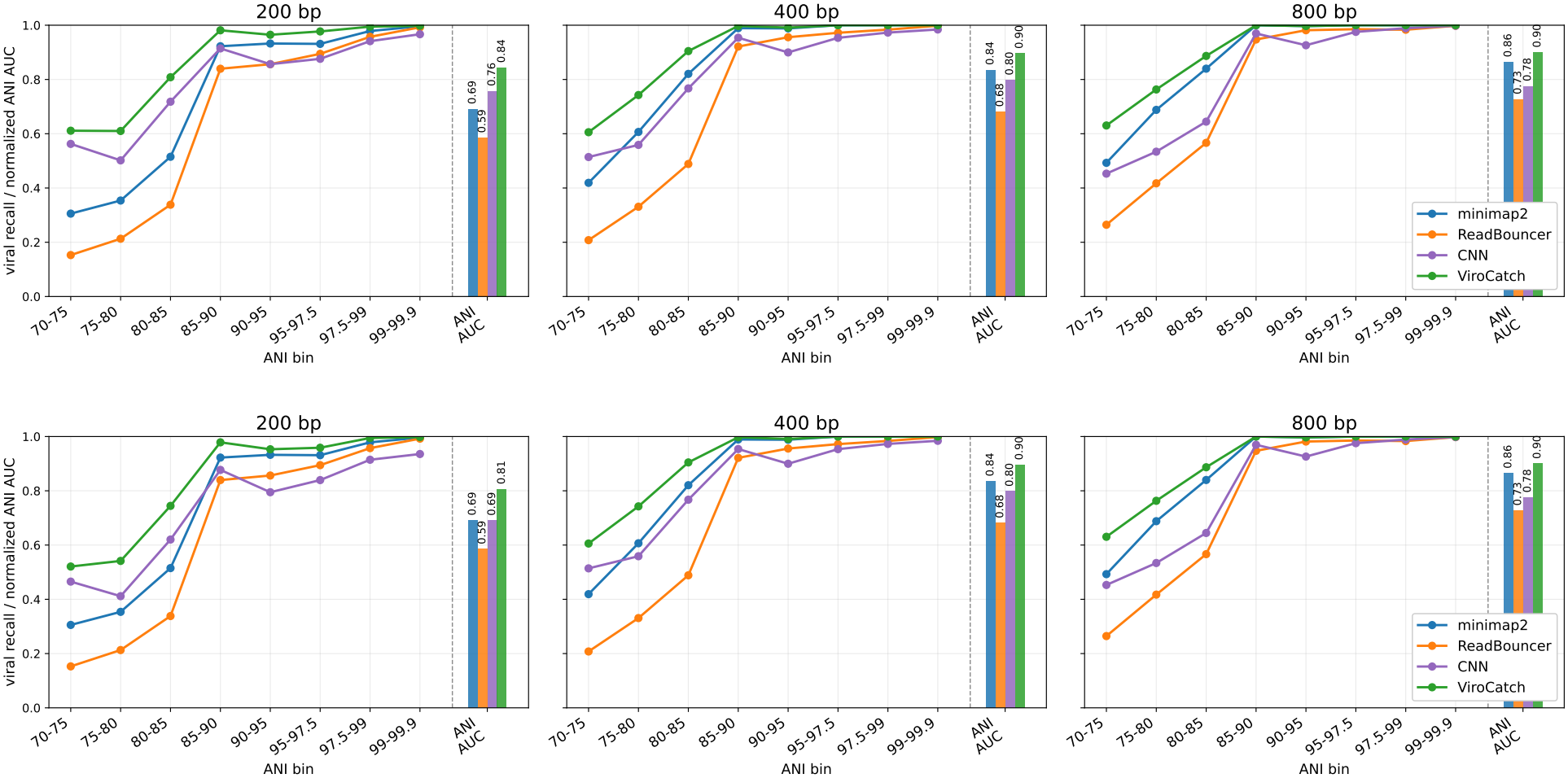
Viral recall by ANI with normalized ANI-recall AUC at the 90% (top) and 95% (bottom) validation background-rejection operating points, complementing the 99% operating point used in main Fig. 1B.

#### Additional spike-in levels

Beyond the primary 0.01% level (main Fig. 1D), the ViroCatch enrichment advantage persists at 0.05% and 0.1% spike-in (Fig. S5).

**Figure S5:**
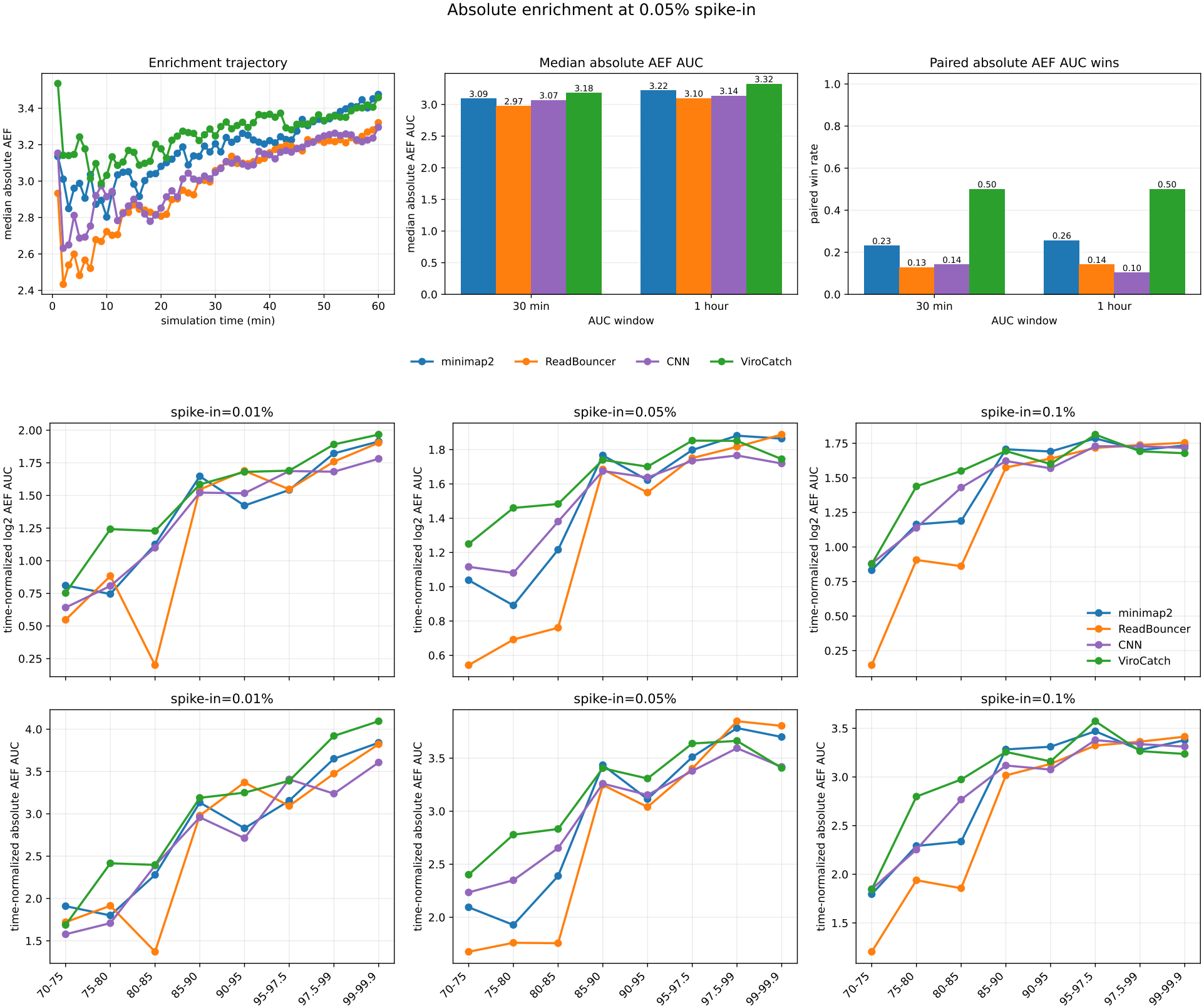
Wastewater spike-in enrichment beyond the primary level. **Top:** Absolute enrichment at 0.05% spike-in. **Bottom:** AEF AUC by ANI bin, spike-in level, and method across the full grid (0.01%, 0.05%, and 0.1%).

#### Contributions of ViroCatch components throughout the 2-hour playback run

The CNN fallback rescued a substantial proportion of spike-in viral reads missed by minimap2, with a slight increase in non-viral background read retention (Fig. S6).

**Figure S6:**
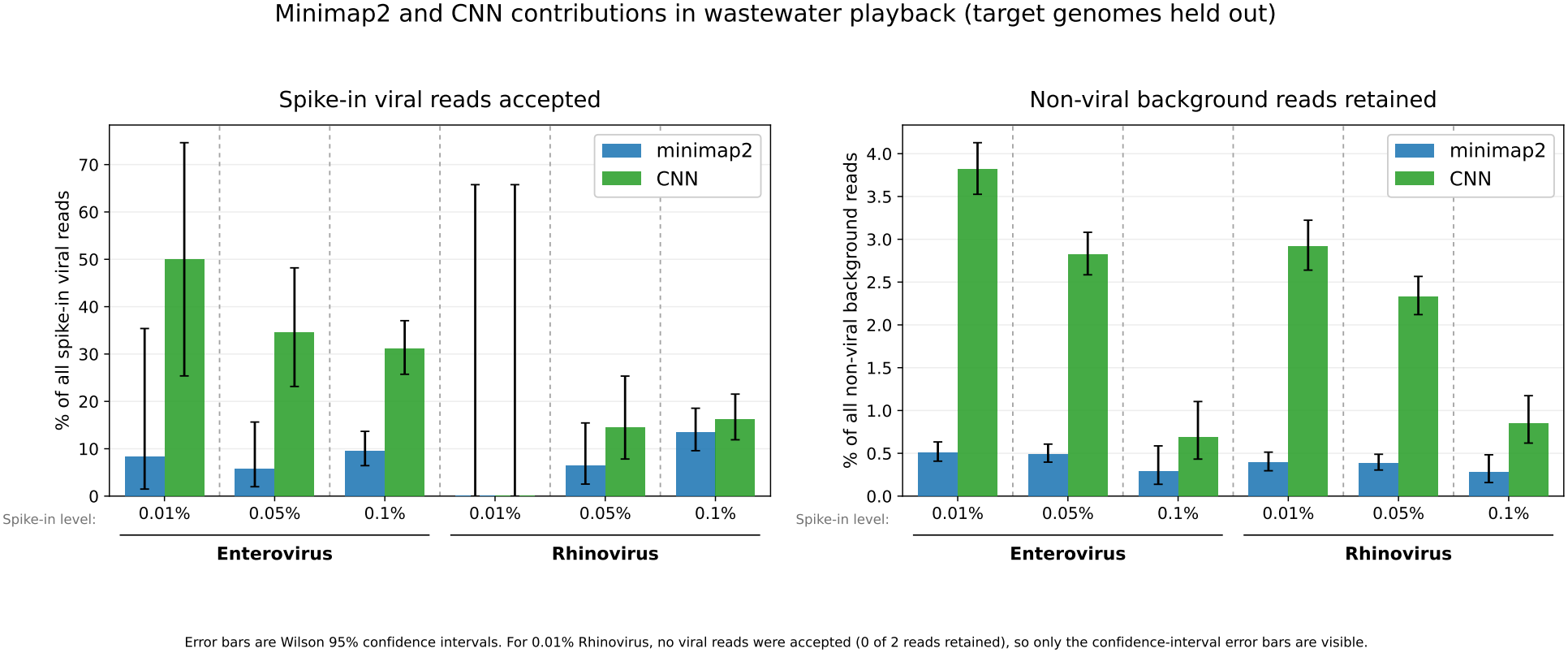
Viral and non-viral background reads accepted by minimap2 and the CNN fallback. **Left:** Spike-in viral reads accepted by minimap2 and the CNN fallback. **Right:** Non-viral background reads retained by minimap2 and the CNN fallback.

#### Enrichment throughout the 2-hour playback run

The absolute enrichment of the different spiked-in levels increased with ViroCatch throughout the 2-hour spiked-in wastewater playback run (Fig. S7).

**Figure S7:**
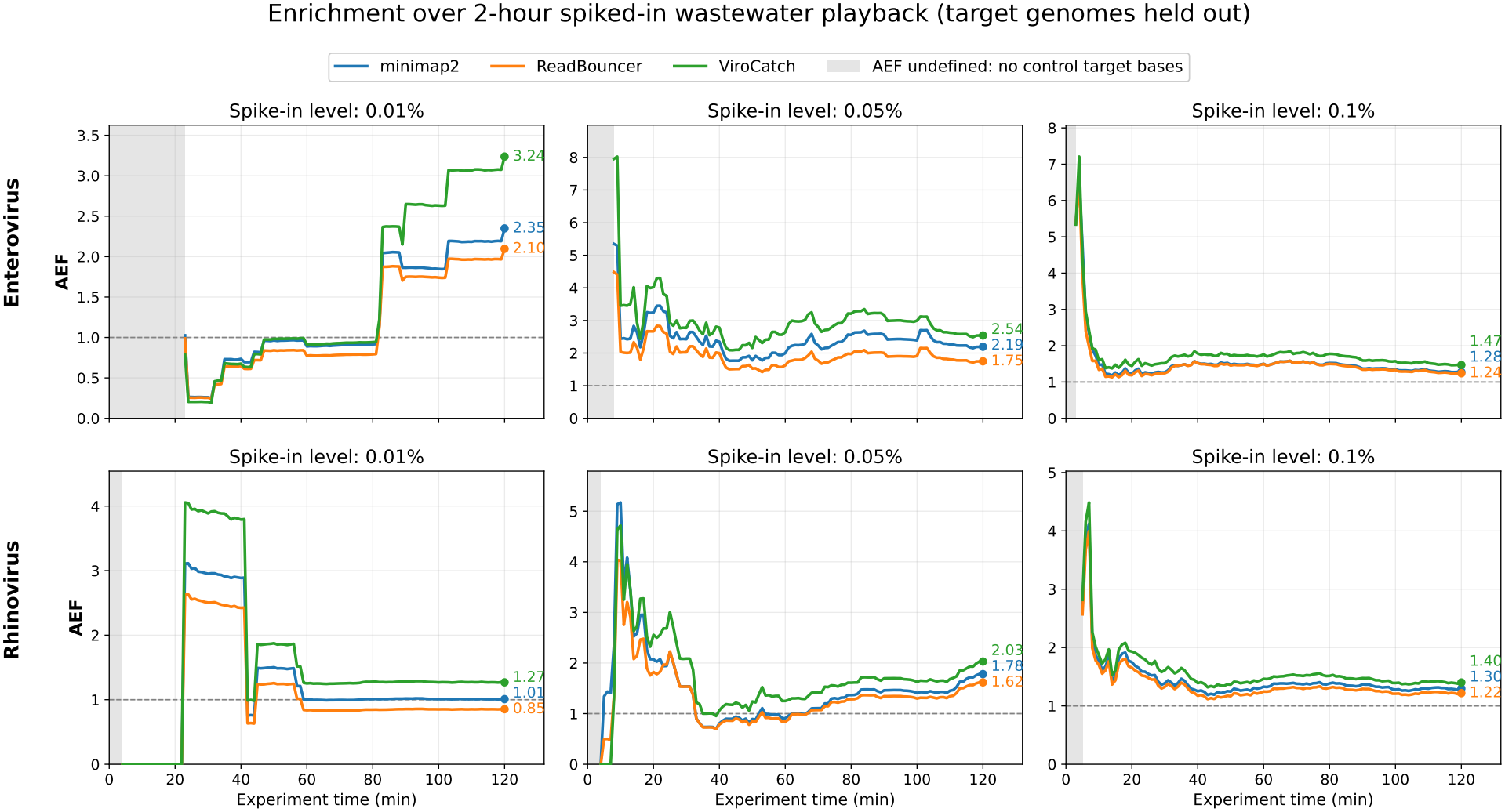
Wastewater spiked-in playback enrichment for the different spiked-in levels. **Top:** Absolute enrichment of the Enterovirus target species. **Bottom:** Absolute enrichment of the Rhinovirus target species.

#### Operational speed

Because the CNN runs only on minimap2-negative chunks, ViroCatch adds negligible cost over the CNN alone: in the mixture evaluation the mapping stage processed ∼2.7*×*10^5^ reads/s (∼0.004 ms/read), the CNN ∼3.0*×*10^3^ reads/s (∼0.33 ms/read), and the hybrid ∼3.0*×*10^3^ reads/s (∼0.33 ms/read). The hybrid throughput essentially matches the CNN because most reads are resolved by the fast mapping stage and only the residual minimap2-negative fraction reaches the network.

#### Hardware requirements

The ViroCatch wastewater playback experiment was performed on an Intel Xeon Platinum 8259CL system with 16 vCPUs, 64 GB RAM, and an NVIDIA Tesla T4 GPU with 16 GB VRAM. For real-time deployment, we expect ViroCatch to operate on hardware that meets or exceeds the minimum host specifications recommended by Oxford Nanopore Technologies for the MinION Mk1D (*≥*6-core Intel i5/AMD processor, *≥*16 GB RAM, and NVIDIA RTX 5060 Laptop GPU or better).^1^

## Footnotes

1 Oxford Nanopore Technologies. *MinION Mk1D – device and IT specifications*. Accessed September 2026. https://nanoporetech.com/document/requirements/minion-mk1d-device-and-it-specifications

## References

T. Briese, A. Kapoor, N. Mishra, K. Jain, A. Kumar, O. J. Jabado, and W. I. Lipkin. Virome capture sequencing enables sensitive viral diagnosis and comprehensive virome analysis. mBio, 6(5):e01491–15, 2015. doi: 10.1128/mBio.01491-15.

Y. Che, Y. Xia, L. Liu, A.-D. Li, Y. Yang, and T. Zhang. Mobile antibiotic resistome in wastewater treatment plants revealed by nanopore metagenomic sequencing. Microbiome, 7(1):44, 2019. doi: 10.1186/s40168-019-0663-0.

M. V. A. Corpuz, A. Buonerba, G. Vigliotta, T. Zarra, F. Ballesteros, P. Campiglia, V. Belgiorno, G. Korshin, and V. Naddeo. Viruses in wastewater: occurrence, abundance and detection methods. Science of The Total Environment, 745:140910, 2020. doi: 10.1016/j.scitotenv.2020.140910.

D. Hendrycks, M. Mazeika, and T. Dietterich. Deep anomaly detection with outlier exposure. In International Conference on Learning Representations (ICLR), 2019.

K. K. K. Ko, K. R. Chng, and N. Nagarajan. Metagenomics-enabled microbial surveillance. Nature Microbiology, 7(4):486–496, 2022. ISSN 2058-5276. doi: 10.1038/s41564-022-01089-w. URL https://doi.org/10.1038/s41564-022-01089-w.

S. Kovaka, Y. Fan, B. Ni, W. Timp, and M. C. Schatz. Targeted nanopore sequencing by real-time mapping of raw electrical signal with UNCALLED. Nature Biotechnology, 39(4):431–441, 2021. doi: 10.1038/s41587-020-0731-9.

H. Li. Minimap2: pairwise alignment for nucleotide sequences. Bioinformatics, 34(18):3094–3100, 2018. doi: 10.1093/bioinformatics/bty191.

M. Loose, S. Malla, and M. Stout. Real-time selective sequencing using nanopore technology. Nature Methods, 13(9):751–754, 2016. doi: 10.1038/nmeth.3930.

S. Martin, D. Heavens, Y. Lan, S. Horsfield, M. D. Clark, and R. M. Leggett. Nanopore adaptive sampling: a tool for enrichment of low abundance species in metagenomic samples. Genome Biology, 23 (1):11, 2022. doi: 10.1186/s13059-021-02582-x.

T. Mihara, Y. Nishimura, Y. Shimizu, H. Nishiyama, G. Yoshikawa, H. Uehara, P. Hingamp, S. Goto, and H. Ogata. Linking virus genomes with host taxonomy. Viruses, 8(3):66, 2016. doi: 10.3390/v8030066.

M. Mordig, G. Rätsch, and A. Kahles. SimReadUntil for benchmarking selective sequencing algorithms on ONT devices. Bioinformatics, 40 (5):btae199, 2024. doi: 10.1093/bioinformatics/btae199.

V. Munteanu, M. A. Saldana, D. Dreifuss, W. O. Ouyang, J. Ferdous, F. Mohebbi, J. S. Roseberry, D. Ciorba, V. Bostan, V. Gordeev, N. Drabcinski, J. M. Su, N. Kasianchuk, N. K. Sharma, S. Knyazev, E. Aßmann, A. Lobiuc, M. Covasa, K. A. Crandall, N. C. Wu, C. E. Mason, B. T. Tierney, A. G. Lucaci, R. A. Ophoff, C. Gibas, P. Rzymski, P. Skums, H. Solo-Gabriele, N. Beerenwinkel, A. Zelikovsky, M. Hölzer, A. Smith, and S. Mangul. SARS-CoV-2 wastewater genomic surveillance: approaches, challenges, and opportunities. Genome Biology, 27(1):1, 2026. doi: 10.1186/s13059-025-03927-6.

S. Nayfach, A. P. Camargo, F. Schulz, E. Eloe-Fadrosh, S. Roux, and N. C. Kyrpides. CheckV assesses the quality and completeness of metagenome-assembled viral genomes. Nature Biotechnology, 39(5): 578–585, 2021. doi: 10.1038/s41587-020-00774-7.

N. A. O’Leary et al. Reference sequence (RefSeq) database at NCBI: current status, taxonomic expansion, and functional annotation. Nucleic Acids Research, 44(D1):D733–D745, 2016. doi: 10.1093/nar/gkv1189.

A. Payne, N. Holmes, T. Clarke, R. Munro, B. J. Debebe, and M. Loose. Readfish enables targeted nanopore sequencing of gigabase-sized genomes. Nature Biotechnology, 39:442–450, 2021. doi: 10.1038/s41587-020-00746-x.

R. Peres da Silva, C. Suphavilai, and N. Nagarajan. MetageNN: a memory-efficient neural network taxonomic classifier robust to sequencing errors and missing genomes. BMC Bioinformatics, 25 (Suppl 1):153, 2024. doi: 10.1186/s12859-024-05760-3.

J. Ren, K. Song, C. Deng, N. A. Ahlgren, J. A. Fuhrman, Y. Li, X. Xie, R. Poplin, and F. Sun. Identifying viruses from metagenomic data using deep learning. Quantitative Biology, 8(1):64–77, 2020. doi: 10.1007/s40484-019-0187-4.

J.-U. Ulrich, A. Lutfi, K. Rutzen, and B. Y. Renard. ReadBouncer: precise and scalable adaptive sampling for nanopore sequencing. Bioinformatics, 38(Suppl. 1):i153–i160, 2022. doi: 10.1093/bioinformatics/btac223.

L. Weilguny, N. De Maio, R. Munro, C. Manser, E. Birney, M. Loose, and N. Goldman. Dynamic, adaptive sampling during nanopore sequencing using bayesian experimental design. Nature Biotechnology, 41(7):1018–1025, 2023. doi: 10.1038/s41587-022-01580-z.

R. R. Wick. Badread: simulation of error-prone long reads. Journal of Open Source Software, 4(36):1316, 2019. doi: 10.21105/joss.01316.

W. Xu, J. Top, M. C. Viveen, A. Slyzkyi, N. Hermans, S. van Erp, D. Eiloz, R. Anthony, K. Kremer, and A. C. Schürch. Limited value of nanopore adaptive sampling in a long-read metagenomic profiling workflow of clinical sputum samples. BMC Medical Genomics, 19 (1):8, 2026. doi: 10.1186/s12920-025-02272-8.

L. Yang, Y. Lin, P. Li, K. Wang, J. Li, Y. Liu, X. Bo, M. Ni, P. Li, and H. Song. A comprehensive benchmarking of adaptive sampling tools for nanopore sequencing. Genome Biology, 26(1):281, 2025. doi: 10.1186/s13059-025-03729-w.

## References

I. Loshchilov and F. Hutter. Decoupled weight decay regularization. In International Conference on Learning Representations (ICLR), 2019.

T. Mihara, Y. Nishimura, Y. Shimizu, H. Nishiyama, G. Yoshikawa, H. Uehara, P. Hingamp,S. Goto, and H. Ogata. Linking virus genomes with host taxonomy. Viruses, 8(3):66, 2016. doi: 10.3390/v8030066.

M. Mordig, G. Rätsch, and A. Kahles. SimReadUntil for benchmarking selective sequencing algorithms on ONT devices. Bioinformatics, 40(5):btae199, 2024. doi: 10.1093/bioinformatics/btae199.

S. Nayfach, A. P. Camargo, F. Schulz, E. Eloe-Fadrosh, S. Roux, and N. C. Kyrpides. CheckV assesses the quality and completeness of metagenome-assembled viral genomes. Nature Biotechnology, 39(5):578–585, 2021. doi: 10.1038/s41587-020-00774-7.

A. Paszke, S. Gross, F. Massa, A. Lerer, J. Bradbury, G. Chanan, T. Killeen, Z. Lin, N. Gimelshein, L. Antiga, et al. PyTorch: An imperative style, high-performance deep learning library. In Advances in Neural Information Processing Systems (NeurIPS), volume 32, pages 8024–8035, 2019.

C. Peng, J. Shang, J. Guan, D. Wang, and Y. Sun. ViraLM: empowering virus discovery through the genome foundation model. Bioinformatics, 40(12):btae704, 2024. doi: 10.1093/bioinformatics/btae704.

R. R. Wick. Badread: simulation of error-prone long reads. Journal of Open Source Software, 4 (36):1316, 2019. doi: 10.21105/joss.01316.

